# Extending the Receptive Field of Genomic Foundation Models through Positional Adaptation and Sparse Pretraining

**DOI:** 10.64898/2026.12.17.774749

**Authors:** Elay Dahan, Amit Bleiweiss, Ariel Larey, Jeremy Levy, Yury Nahshan, Raizy Kellerman, Rami Nasser, Guy Leib, Omri Nayshool, Dan Ofer, Tal Zinger, Dan Dominissini, Gideon Rechavi, Nicole Bussola, Shane O’Connell, Dung Hoang, Marissa Wirth, Noam D. Beckmann, Simon Lee, Alexander W. Charney, Nati Daniel, Yoli Shavit

## Abstract

To capture long-range regulatory dependencies, genomic foundation models (GFMs) have scaled context length mainly through subquadratic or state-space architectural redesigns. However, such architectural modifications require costly end-to-end pretraining and risk discarding distributed regulatory motifs due to distinct biological sequence density. Moreover, unlike large language models that often operate via in-context prompting, GFMs routinely require fine-tuning across numerous diverse downstream tasks, making heavy architectures and massive context lengths computationally prohibitive to deploy and adapt in practice. In the meantime, low-budget methods for generalizing position encodings beyond observed context lengths, successfully demonstrated in natural language, remain largely underexplored in genomics. To address this gap, we focus specifically on efficient, position-centric extension strategies that scale context length without full long-context pretraining. Our study includes YaRN, which rescales rotary positional frequencies at inference time and DRoPE, which removes positional encoding after an initial calibration stage. In addition, we introduce SparsePT, a novel sparse pretraining approach that samples ordered, discontinuous windows from large genomic regions while preserving their true genomic coordinates. We evaluate these methods on standard genomic benchmarks capturing interactions at different scales. We show that post-hoc context extension enables GFMs trained on short contexts to match the performance of native long-context models across lengths from 32K to 1M tokens. Across supervised long-context tasks, low-budget extension methods consistently improve upon GFM baselines. However, a comparison of YaRN, DRoPE, and SparsePT reveals that no single approach dominates, presenting distinct performance trade-offs depending on the downstream task. Overall, our study highlights efficient position generalization methods as a viable pathway for scaling GFMs without the compute burden of full long-context pre-training.

## 1 Introduction

Modeling long genomic sequences is biologically crucial for understanding distal regulatory mechanisms, such as enhancer-promoter interactions, structural variations, and macro-scale chromatin topologies. To capture these complex, non-linear dependencies, Transformer-based Genomic Foundation Models (GFMs) leverage self-attention, which theoretically relates distant nucleotides without signal decay [1–4]. However, standard Transformers are severely constrained in practice by the quadratic *O* (*N*^2^) computational complexity of self-attention. Existing alternatives, which leverage subquadratic architectures such as state-space models [5–8] or long convolutional architectures [9–11], scale more efficiently but face trade-offs between computational overhead and competitive downstream performance compared to state-of-the-art Transformer-based models [3]. Crucially, unlike large language models that often operate via in-context prompting, GFMs routinely require fine-tuning across numerous diverse downstream tasks [12], making heavy architectures and massive context lengths computationally prohibitive to deploy and adapt in practice.

To scale self-attention without incurring quadratic costs, genomic models often adopt natural language processing (NLP) compression strategies like CNN pooling or Byte Pair Encoding (BPE) [2, 3]. Yet, applying NLP length-scaling methods to sequence biology is not straightforward. While natural language relies heavily on local, directional syntax, genomes consist of compact functional motifs scattered across vast non-coding regions. Applying naive frequency compression or positional biases directly to DNA can therefore distort semantic attention patterns and disrupt motif detection. This issue traces back to the positional representations standard in contemporary GFMs: Rotary Position Embeddings (RoPE) [13] and Attention with Linear Biases (ALiBi) [14]. Although ALiBi allows zero-shot length extrapolation, its monotonic distance penalty assumes a strictly linear sequence, effectively blinding the model to long-range, non-linear 3D chromatin interactions. RoPE, on the other hand, suffers from severe phase shifts when extrapolated beyond its training window, diluting attention scores and sharply degrading performance. Modern large language models (LLMs) have largely resolved these extrapolation limits using post-training context extension techniques that require little to no retraining [15–18]. However, with few exceptions, such as early tests with NTK-aware scaling [19], these lightweight approaches remain largely underexplored for GFMs.

To address these challenges, we investigate whether the receptive field of pretrained GFMs can be extended without requiring dense long-context pretraining. We study three complementary approaches: YaRN, which rescales RoPE frequencies at inference time; DRoPE, which removes positional encoding after an initial calibration stage; and SparsePT, our proposed method, that trains on ordered genomic windows sampled across large parent regions, while preserving their true genomic coordinates. We evaluate these approaches across two distinct model families, the masked-language-model encoder DNABERT-2 and the autoregressive Evo2 architecture. In order to establish the tradeoffs between performance, latency and effect of context length we use two complementary benchmarks: DNALongBench [20] which specifically targets long-range prediction tasks and GFMBench-API [12], which presents diverse tasks with varying context lengths.

Our results demonstrate that post-hoc context extension enables GFMs trained on short contexts to match or exceed the performance of native long-context models across lengths without incurring the computational cost of full long-context pre-training. Moreover, we show that the preferred strategy depends on the model, task, and evaluation metric. For example, when evaluating context extension for DNABERT-2 on DNALongBench [20], we find that YaRN achieves the strongest mean AUROC on the Enhancer–Target Gene Prediction (ETGP) task, while SparsePT achieves the strongest mean on eQTL classification. For Evo2, SparsePT consistently yields larger gains compared to YaRN across DNALongBench tasks and achieves the highest ETGP AUPRC and mean eQTL AUROC among all evaluated configurations. Evaluation on GFMBench-API [12] further shows that YaRN, DRoPE, and SparsePT preserve different aspects of variant-effect signal as genomic context expands.

In summary, our core contributions are as follows:

- We systematically evaluate three complementary, low-budget alternatives to dense long-context pretraining on the DNALongBench and GFMBench-API benchmarks, across masked and autoregressive GFM architectures.
- We introduce SparsePT, an efficient pretraining framework that trains models on ordered, discontinuous genomic windows sampled from broad distal regions while strictly preserving native genomic coordinates, mitigating quadratic pretraining overhead without sacrificing distal biological context.
- We find that post-hoc context extension allows short-context models to match or exceed native long-context baselines, revealing distinct architectural and task-dependent trade-offs across variant-effect and distal regulatory targets that inform practical deployment in resource-constrained fine-tuning regimes.

## 2 Materials and methods

### 2.1 Models and positional adaptation

We evaluate DNABERT-2, a bidirectional masked-language-model encoder [2], and Evo2-1B-8K, an autoregressive genomic model [11]. Comparisons are performed within each family because the models differ in architecture, tokenization, and pretraining objective.

For DNABERT-2, all configurations start from the same public checkpoint and undergo continual pretraining on the original multi-species corpus for 0.5B tokens, using 128-token inputs. We compare five configurations: retained ALiBi, replacement of ALiBi with RoPE, inference-time YaRN scaling of the RoPE model, removal of RoPE followed by recalibration (DRoPE), and sparse continual pretraining (SparsePT). DRoPE retains RoPE for the first 100M tokens and removes it for the remaining 400M. YaRN modifies the RoPE frequency schedule without updating model weights [16]; for DNABERT-2, this inference-only step follows training of the RoPE-compatible checkpoint. Figure 1 illustrates the YaRN and DRoPE workflows for DNABERT-2.

**Figure 1.**
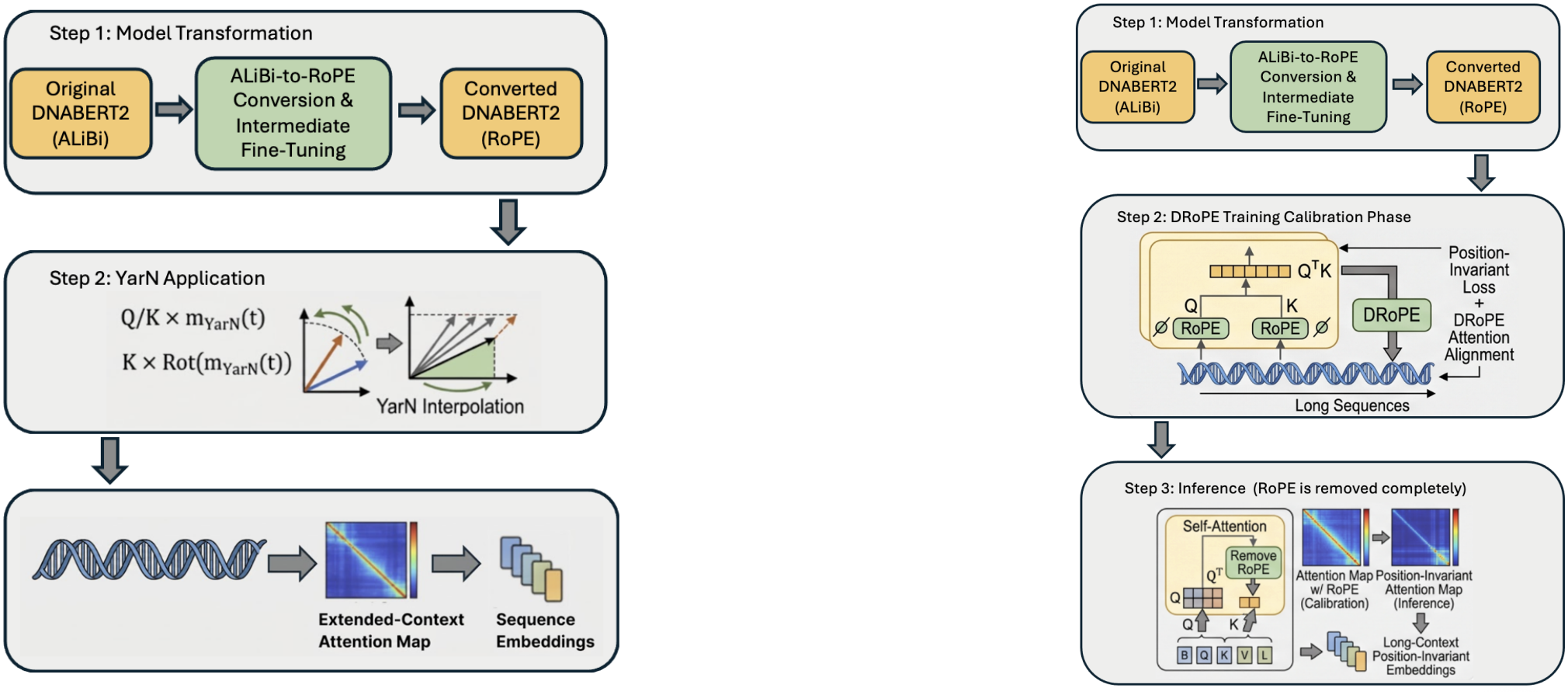
Positional adaptation of DNABERT-2 after conversion from ALiBi to RoPE. Left: YaRN rescales rotary frequencies at inference time. Right: DRoPE retains RoPE for the first 100M training tokens, then removes it for the remaining 400M tokens and for inference.

For Evo2, we compare the original 8,192-token RoPE checkpoint, inference-time YaRN, and SparsePT. DRoPE is evaluated only on DNABERT-2. Detailed adaptation schedules and positional formulations are provided in Supplementary Sections S1 and S2.

### 2.2 Sparse pretraining

YaRN extends the model’s positional range at inference time, but provides no additional training through which the model can learn to use sequence information across the newly accessible genomic distances. SparsePT complements positional scaling with a short, efficient continual-pretraining stage that exposes the model to distal genomic context while keeping the number of processed tokens fixed.

We sample ordered windows from a larger parent region, pack their tokens into one input, and assign RoPE position IDs that preserve their original genomic coordinates. The model therefore encounters widely separated genomic elements together with their true positional relationships, without processing the intervening sequence. This allows adaptation to long-range sequence dependencies under the original pretraining objective, while retaining the computational cost associated with short packed inputs.

For DNABERT-2, training mixes 30% contiguous and 70% sparse examples, with sparse windows drawn from 100-kb parent regions. Both use the masked-language-modeling objective and a packed length of 128 tokens. For Evo2, sparse examples are drawn from 131,072-bp regions and provide 8,192 input tokens. Autoregressive targets crossing artificial joins between windows are excluded from the loss. Genomic position IDs affect Evo2’s Transformer attention layers; its Hyena layers operate over the packed sequence order.

Sparse pretraining uses unscaled genomic coordinates, without YaRN or NTK scaling. Unlike inference-time positional adaptation, SparsePT changes both the training distribution and the positional range encountered during optimization. Sampling procedures and loss definitions are provided in Supplementary Section S3.

### 2.3 Evaluation

We evaluate three complementary properties. DNALongBench [20] measures long-range regulatory prediction through enhancer–target gene prediction and allele-specific eQTL prediction across nine tissues. Task-specific heads are trained over frozen backbone representations. We report AUROC and AUPRC, emphasizing AUPRC because positive examples are rare; eQTL results are unweighted means across tissues.

GFMBench-API [12] measures robustness as genuine variant-centered genomic context expands. BRCA1 prediction is evaluated zero-shot from 1K to 131K bp, while causal eQTL and mQTL classification use linear probes from 1K to 32K bp. Short-context retention is assessed for DNABERT-2 using supervised GUE tasks and zero-shot BEND tasks, comparing ALiBi, DRoPE, and SparsePT. Scoring functions, metrics, and probe-training settings are detailed in Supplementary Section S4.

## 3 Results and discussion

We compare positional adaptation and sparse continual pretraining in DNABERT-2 and Evo2 using DNALongBench [20] for long-range regulatory prediction and GFMBench-API [12] for robustness to context expansion and short-context performance. Comparisons are made within each model family; model configurations and evaluation protocols are described in the Materials and methods.

### 3.1 DNALONGBENCH: Long-range regulatory prediction

SparsePT achieves the highest enhancer–target gene prediction (ETGP) AUPRC in both model families, improving over the respective DNABERT-2 and Evo2 baselines by 7.0% and 21.6% (Table 1). AUPRC is particularly informative here because positive examples comprise only 3.7% of the ETGP test set. For DNABERT-2, YaRN instead achieves the highest ETGP AUROC, indicating that the preferred adaptation depends on the evaluation metric.

**Table 1.** DNALONGBENCH results for enhancer–target gene prediction (ETGP) and tissue-specific eQTL prediction. eQTL scores are unweighted means across nine tissues. Within our experiments, bold indicates the best method in each model family for each metric. In the paper-reported block, bold indicates the best published reference result. The original DNALONGBENCH study did not report mean eQTL AUPRC; these entries are denoted by “–”. Higher is better for all metrics.

| **Model family** | **Method** | **ETGP** |  | **Mean eQTL** |  |
|  |  | **AUROC** | **AUPRC** | **AUROC** | **AUPRC** |
|---|---|---|---|---|---|
| *Paper-reported DNALONGBENCH reference models* |  |  |  |  |  |
| Expert models | ABC / Enformer | **0.926** | **0.407** | **0.681** | – |
| Supervised baseline | CNN | 0.797 | 0.310 | 0.528 | – |
| HyenaDNA | Medium-450K | 0.828 | 0.249 | 0.514 | – |
| Caduceus | Ph | 0.826 | 0.380 | 0.565 | – |
| Caduceus | PS | 0.821 | 0.376 | 0.537 | – |
| *Our context-extension runs* |  |  |  |  |  |
| DNABERT-2 | AliBi (Baseline) | 0.8279 | 0.4343 | 0.7551 | 0.1687 |
| DNABERT-2 | RoPE | 0.8894 | 0.4398 | 0.7454 | 0.1521 |
| DNABERT-2 | YaRN | **0.9156** | 0.4596 | 0.7515 | 0.1563 |
| DNABERT-2 | DRoPE | 0.8983 | 0.4590 | 0.7412 | **0.1767** |
| DNABERT-2 | SparsePT | 0.9044 | **0.4646** | **0.7570** | 0.1684 |
| Evo2 | RoPE (Baseline) | 0.8346 | 0.4364 | 0.7532 | **0.1667** |
| Evo2 | YaRN | 0.8204 | 0.4713 | 0.7520 | 0.1513 |
| Evo2 | SparsePT | **0.8415** | **0.5307** | **0.7555** | 0.1568 |

The benefits are less consistent on tissue-specific eQTL prediction. SparsePT achieves the highest mean AUROC in both families, but improvements over the respective baselines are small. For AUPRC, DRoPE performs best within DNABERT-2, whereas neither Evo2 adaptation improves over its baseline. SparsePT therefore benefits enhancer–gene prediction more consistently than eQTL prediction.

Relative to the published DNALongBench references, all evaluated configurations achieve higher ETGP AUPRC, while the expert-model reference retains the highest ETGP AUROC. These comparisons provide benchmark context; the within-family comparisons more directly assess the effects of adaptation.

### 3.2 GFMBench-API: Robustness to context expansion

A model that handles long inputs well on long-range tasks may still degrade on variant-centered tasks when the input window grows, because the local signal around the variant can be diluted by the added flanking sequence. GFMBench-API tests this by expanding variant-centered windows with genuine surrounding genomic sequence and measuring whether the model’s predictive performance is retained as context length increases (Figures 2 and 3).

**Figure 2.**
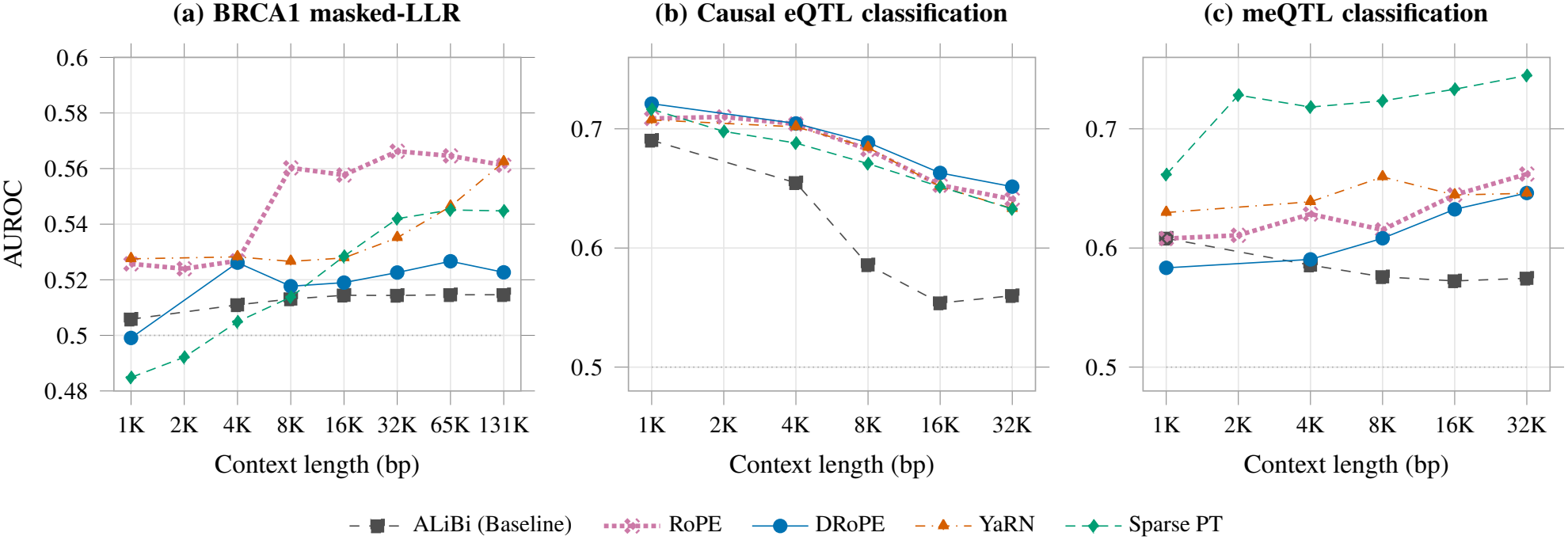
Robustness of DNABERT-2 variants under context expansion on GFMBench-API. Panel (a) evaluates zero-shot BRCA1 functional-effect prediction using masked-LLR, while panels (b) and (c) report supervised linear-probe AUROC for causal eQTL and meQTL classification. Sparse PT denotes the sparse-pretrained model evaluated with YaRN context scaling. RoPE and YaRN provide the strongest long-context BRCA1 performance, while sparse pretraining improves from 0.485 at 1K to approximately 0.545 at 131K. DRoPE yields the strongest causal-eQTL result at 32K, reaching 0.651 AUROC, while SparsePT reaches 0.633. Sparse pretraining substantially improves meQTL classification, reaching 0.745 AUROC at 32K.

**Figure 3.**
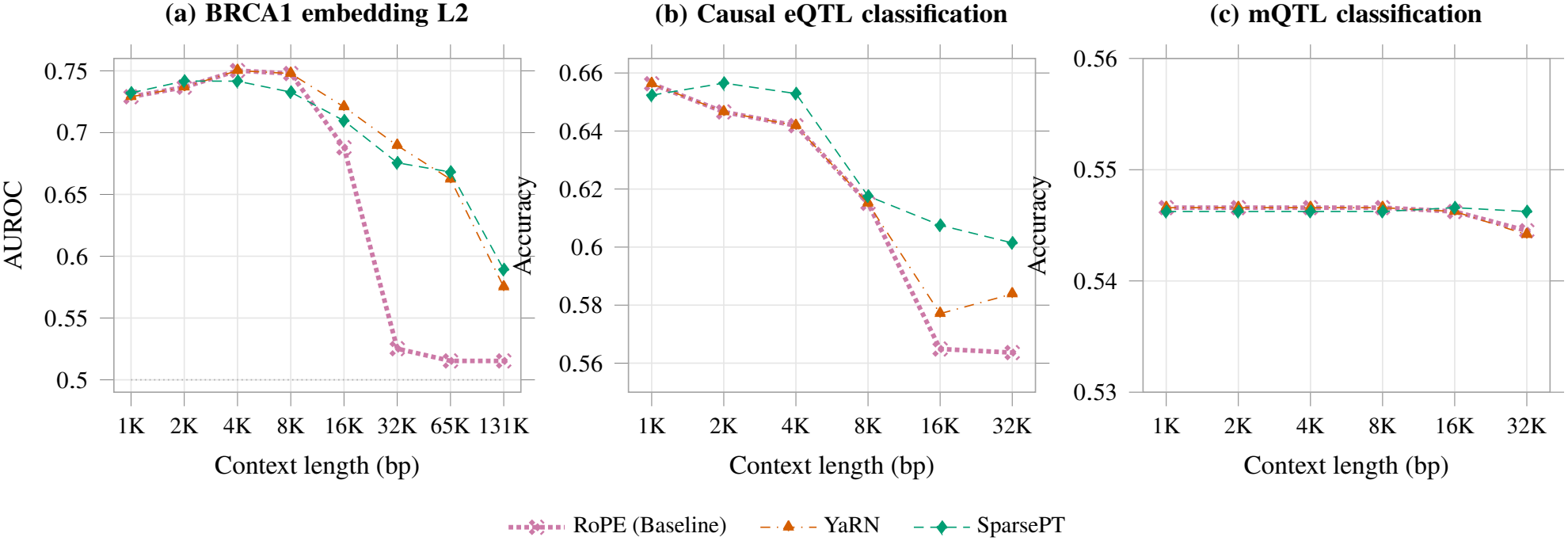
Robustness of Evo2-1B-8K under context expansion on GFMBench-API. Panel (a) reports zero-shot BRCA1 functional-effect prediction using the *L*_2_ distance between reference and alternative sequence embeddings. Panels (b) and (c) report classification accuracy for causal eQTL and mQTL, respectively. Beyond the native 8K context, raw RoPE loses substantial BRCA1 discriminative signal, whereas YaRN and SparsePT retain stronger performance. YaRN performs best at 16K and 32K, while SparsePT performs best at 65K and 131K, reaching 0.589 AUROC at 131K, a 14.3% improvement over raw RoPE. SparsePT provides the strongest causal-eQTL accuracy from 2K through the longest evaluated context of 32K, where it reaches 0.601, a 6.7% improvement over raw RoPE. Differences in mQTL accuracy are comparatively small, with SparsePT improving over raw RoPE by only 0.3% at 32K. The dotted line in panel (a) denotes random-ranking AUROC.

On zero-shot BRCA1 prediction, Evo2 performance deteriorates sharply beyond its native 8K context: baseline AUROC falls from 0.748 at 8K to 0.515 at 131K. YaRN and SparsePT mitigate this loss, reaching 0.575 and 0.589 at 131K, respectively, but neither preserves native-context performance. For DNABERT-2, RoPE and YaRN provide the strongest long-context BRCA1 performance; SparsePT improves as context grows but remains below both at 131K.

Supervised variant classification shows a different pattern. At 32K, DRoPE achieves the highest DNABERT-2 causal-eQTL AUROC, whereas SparsePT achieves the highest mQTL AUROC. For Evo2, SparsePT provides the highest causal-eQTL accuracy at 32K, while mQTL accuracy changes little across methods or context lengths. Thus, adaptation can reduce the loss of predictive information at longer contexts, but its effectiveness depends on the task and scoring protocol.

### 3.3 Short-context performance and trade-offs

The long-context gains of SparsePT and DRoPE do not uniformly preserve DNABERT-2 performance on short-context tasks (Table 2). On GUE, transcription-factor binding performance remains close to baseline, and both methods improve promoter prediction. However, both reduce splice-site AUROC and AUPRC, with MCC falling to zero from an already low baseline.

**Table 2.** Performance on native short-context GUE and BEND tasks. ALiBi is the baseline, and the values in parentheses report the relative percentage change from ALiBi for the corresponding metric. Bold indicates the best result for each task and metric. MCC is not reported for BEND, and relative changes in splice-site MCC are omitted because the baseline is close to zero. Higher is better.

| **Task** | **Length (bp)** | **Method** | **MCC** | **AUROC** | **AUPRC** |
|---|---|---|---|---|---|
| GUE TF Binding | 100 | ALiBi (baseline) | 0.485 | 0.832 | **0.824** |
|  |  | SparsePT | **0.524** (+8.0%) | **0.836** (+0.5%) | 0.821 (−0.4%) |
|  |  | DRoPE | 0.482 (−0.6%) | 0.827 (−0.6%) | 0.816 (−1.0%) |
| GUE Promoter | 300 | ALiBi (baseline) | 0.672 | 0.909 | 0.896 |
|  |  | SparsePT | 0.677 (+0.7%) | 0.913 (+0.4%) | 0.902 (+0.7%) |
|  |  | DRoPE | **0.705** (+4.9%) | **0.923** (+1.5%) | **0.914** (+2.0%) |
| GUE Splice Site | 400 | ALiBi (baseline) | **0.014** | **0.681** | **0.473** |
|  |  | SparsePT | 0.000 (*n/a*) | 0.613 (−10.0%) | 0.420 (−11.2%) |
|  |  | DRoPE | 0.000 (*n/a*) | 0.621 (−8.8%) | 0.423 (−10.6%) |
| BEND Expression Effect | 1,024 | ALiBi (baseline) | – | **0.5482** | **0.0868** |
|  |  | SparsePT | – | 0.4757 (−13.2%) | 0.0700 (−19.4%) |
|  |  | DRoPE | – | 0.4509 (−17.7%) | 0.0632 (−27.2%) |
| BEND Disease Variant | 1,024 | ALiBi (baseline) | – | **0.6675** | **0.1449** |
|  |  | SparsePT | – | 0.4583 (−31.3%) | 0.0662 (−54.3%) |
|  |  | DRoPE | – | 0.4517 (−32.3%) | 0.0640 (−55.8%) |

The losses are larger on the zero-shot BEND tasks. Both adaptations reduce expression-effect and disease-variant prediction performance. For disease variants, AUROC falls from 0.668 with ALiBi to 0.458 with SparsePT and 0.452 with DRoPE. These results show that improved long-range regulatory prediction can coexist with substantial losses in local variant scoring.

Taken together, the evaluations support task-specific adaptation rather than a universally superior extension method. SparsePT delivers consistent ETGP AUPRC gains, while positional methods retain advantages on several variant tasks. Short-context retention must therefore be evaluated alongside long-context performance.

## 4 Discussion

Our results show that long-context capability in genomic foundation models does not have to come from expensive long-context pretraining. We summarize the main findings below.

### Post-hoc extension matches native long-context models on long-range tasks

On tasks that require long context, low-budget positional adaptation of short-context models outperforms or matches native long-context models, without the compute cost of full long-context pretraining.

### No single method dominates, but SparsePT is the strongest on supervised tasks

Among the compared methods, SparsePT gives the strongest average supervised long-context performance in both model families. For DNABERT-2, it achieves the best ETGP AUPRC and mean eQTL AUROC, as well as the best average rank across the four DNALongBench metrics. For Evo2, it outperforms YaRN on all four metrics and improves over raw RoPE on three of four, including a 21.6% gain in ETGP AUPRC. YaRN remains a competitive plug-and-play option for models that already use RoPE, since it requires no additional training. DRoPE gives targeted advantages in mean eQTL AUPRC, causal-eQTL robustness, and promoter prediction.

### Context expansion has a cost on tasks that do not need it

When tasks do not strictly require long context, performance drops as the context window is expanded, for both the unmodified baselines and the adapted models. The adapted models degrade less. In supervised tasks, SparsePT, YaRN, and DRoPE generally preserve stronger representations under context expansion than the baselines. In the zero-shot setting, SparsePT most effectively mitigates the collapse of Evo2 on BRCA1 at long contexts. Context extension should therefore be chosen together with the downstream protocol. Extended models benefit supervised long-range prediction, whereas the original positional configuration may remain preferable for local, zero-shot variant scoring.

### Practical guidance

Overall, no method is best on every task, but together the results offer a practical basis for choosing among the three approaches. Sparse pretraining is the best choice when a short continued-pretraining budget is available and supervised long-range accuracy is the priority. Inference-time frequency scaling (YaRN) is the cheapest option for RoPE-based models. Positional removal (DRoPE) is a lightweight alternative that suits tasks such as promoter prediction and causal-eQTL classification. Because this approach changes only positional handling, it can be applied to existing pretrained GFMs without redesigning their architecture.

## 5 Conclusion

In this work, we studied whether genomic foundation models trained on short contexts can be extended to long-range inputs without costly long-context pretraining. We evaluated three low-budget approaches: inference-time frequency scaling (YaRN), positional removal (DRoPE), and sparse continual pretraining (SparsePT), on DNALongBench and GFMBench-API across a masked (DNABERT-2) and an autoregressive (Evo2) model.

Our main findings are as follows. First, post-hoc context extension allows short-context GFMs to match or exceed native long-context models on long-range tasks, at a fraction of the compute cost. Second, no single method dominates: SparsePT gives the strongest supervised long-context performance, while YaRN and DRoPE offer simple, training-free or lightweight alternatives with their own strengths. Third, expanding context has a cost on tasks that do not need it, and adapted models degrade less than unmodified baselines, so the choice of context configuration should be tied to the downstream protocol.

Together, these results suggest that position generalization is a viable and efficient route to scaling GFMs, and a practical alternative to full long-context pretraining. Future work could extend this analysis to additional architectures and longer contexts, and combine these methods with each other.

## Abbreviations

GFM: Genomic Foundation Model
RoPE: Rotary Position Embedding
YaRN: Yet another RoPE extensioN
DRoPE: Dropping Positional Embeddings
SparsePT: Sparse Pretraining.

## Supplementary material

### S1 Positional mechanisms and length extrapolation

#### Rotary position embeddings

RoPE [13] introduces positional information by rotating query and key coordinates before attention. For one coordinate pair, the rotation at position *p* and frequency *ω* is

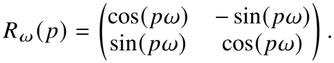

The rotated query and key are 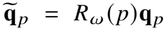 and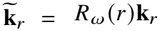. Their interaction satisfies

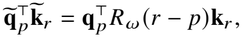

so the positional contribution depends on relative displacement. The transformation is applied independently across coordinate pairs with different frequencies.

For rotary dimension *d*_*r*_ and base *b*, the frequencies are

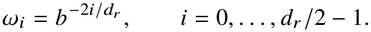

At positions beyond the training range, these frequencies generate phases not encountered during optimization. RoPE therefore supports variable sequence lengths computationally without guaranteeing reliable extrapolation.

#### Attention with linear biases

ALiBi [14] adds a distance penalty directly to attention logits. For attention head *h*,

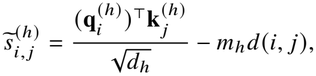

where *m*_*h*_ > 0 is a fixed, head-specific slope. For bidirectional attention, the distance penalty can be written using *d* (*i, j*) = |*p*_*i*_ − *p* _*j*_ |; under causal attention, visible keys satisfy *p* _*j*_ ≤*p*_*i*_ and *d* (*i, j*) = *p*_*i*_ − *p* _*j*_. The bias is added after query–key scaling. For otherwise equal content scores, the unnormalized attention weights decrease as exp [−*m*_*h*_*d* (*i, j*)]. ALiBi thus imposes a fixed preference for nearby positions. Genomic distance is biologically informative: contact probability generally decreases with separation, while domains, compartments, and focal loops produce structured departures from this average [21–23]. This motivates evaluating alternative positional mechanisms without assuming that genomic distance is irrelevant.

#### YaRN frequency scaling

YaRN [16] extends the RoPE operating range through frequency-dependent interpolation. For extension factor *s*, its frequency modification can be expressed schematically as

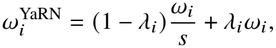

where λ_*i*_ preserves higher-frequency components and compresses lower-frequency components, with a transition between the two regimes. Attention rescaling may additionally be used to control logit magnitude.

We apply YaRN during evaluation without updating model weights. For DNABERT-2, ALiBi must first be replaced by RoPE and the resulting model calibrated through continual pretraining. Evo2 already uses RoPE and does not require this conversion. NTK-aware scaling [24] is related background rather than a separately evaluated configuration.

#### DRoPE

DRoPE [17] removes the explicit positional mechanism and continues training to recalibrate the remaining parameters. In our RoPE-converted DNABERT-2 implementation, this replaces rotated query–key interactions with unrotated dot products:

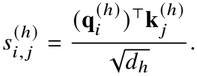

The token embeddings, attention projections, and feed-forward blocks are retained. RoPE is removed from every attention layer, and recalibration uses the masked-language-modeling objective.

Removing RoPE eliminates its position-dependent rotations; it does not reduce the quadratic cost of dense self-attention or guarantee retention of downstream performance.

### S2 Model configurations and adaptation schedules

#### DNABERT-2

All branches are initialized from the same public DNABERT-2 checkpoint and use the original multi-species corpus. Each branch processes 0.5B tokens with a packed input length of 128 tokens.

##### ALiBi baseline

The original positional mechanism is retained throughout continual pretraining. This provides the baseline under the same token budget as the adapted DNABERT-2 branches.

##### RoPE baseline and YaRN

ALiBi is replaced with RoPE before continual pretraining. The model is trained for the full 0.5B-token budget and evaluated either with its unscaled RoPE schedule or with inference-time YaRN. These two configurations isolate the effect of scaling on the calibrated RoPE checkpoint.

##### DroPE

The model undergoes the same initial ALiBi-to-RoPE conversion. RoPE is retained for 100M tokens, corresponding to 20% of the adaptation budget, and then removed. Training continues for the remaining 400M tokens. The DRoPE implementation is adapted to genomic inputs and the DNABERT-2 architecture.

##### SparsePT

The RoPE-compatible architecture is trained using a mixture of contiguous and sparse examples under the same 0.5B-token budget. Sparse examples preserve distal genomic coordinates as described in Supplementary Section S3.

#### Evo2

Experiments use Evo2-1B-8K, whose native context contains 8,192 tokens. The baseline retains the original checkpoint and RoPE schedule. YaRN modifies only the inference-time frequency schedule. SparsePT continues autoregressive training using windows sampled from 131,072-bp parent regions.

Dense and sparse training examples have equal input lengths. This matches the number of processed tokens per example, but does not by itself establish equal total adaptation compute between SparsePT and the original checkpoint.

### S3 Sparse sampling, position IDs, and training objectives

#### Packed sequence construction

Let *W*_1_, …, *W*_*K*_ be windows sampled in genomic order from one parent region. The packed input is

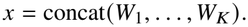

Each retained token has a packed index *i* and an associated genomic coordinate *g*_*i*_. RoPE receives the genomic coordinate rather than the packed index. Consequently, tokens adjacent in the packed input can retain a large positional separation.

The number of processed tokens is fixed independently of the parent-region span. SparsePT therefore increases the span represented during training without constructing dense attention over every intervening base. It does not reconstruct omitted sequence or remove the cost of dense attention when long contiguous inputs are evaluated.

Neither implementation applies interpolation, NTK scaling, or YaRN during sparse pretraining.

#### DNABERT-2 sampling and masked-language modeling

Training batches contain 30% dense and 70% sparse examples. Dense examples are contiguous 128-token sequences. The sparse sampling specification uses eight ordered 512-bp candidate windows from a 100-kb parent region, with gaps increasing geometrically from 32 to 32,768 bp. The final model input contains 128 tokens.

Both example types use masked-language modeling. For selected prediction positions, the 80/10/10 corruption scheme replaces 80% with the mask token, 10% with a random token, and leaves 10% unchanged. With masked-position set *M*, the objective is

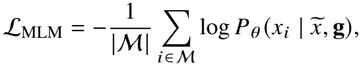

where 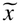 is the corrupted sequence and **g** contains the position IDs. The loss is averaged over selected positions without additional example or target weighting.

#### Evo2 sampling and autoregressive training

Dense examples contain a contiguous 8,193-base crop, yielding 8,192 input tokens and shifted prediction targets. Sparse examples concatenate eight ordered windows totaling 8,193 bases from a 131,072-bp parent region.

Predictions crossing artificial joins are excluded from the loss. Let *V* contain valid prediction indices for which *x*_*t*_ and *x*_*t* +1_ belong to the same sampled window. The objective is

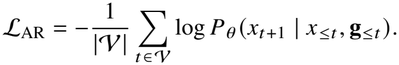

Excluding join-crossing targets avoids treating separated bases as adjacent genomic prediction pairs. Earlier sampled windows remain available as causal context.

Genomic position IDs modify the Transformer attention layers. Hyena convolutional layers operate over the packed sequence order and therefore do not directly encode the omitted genomic gaps.

### S4 Downstream evaluation protocols

#### DNALongBench

DNALongBench [20] evaluates enhancer–target gene prediction (ETGP) using 450-kb contexts and allele-specific eQTL prediction using paired 450-kb allele contexts across nine tissues. Backbone representations are computed and cached separately for the training, validation, and test sets. Only the task-specific prediction head is optimized.

The default head-training configuration uses 10 epochs, a learning rate of 6 × 10^−4^, weight decay of 0.01, and seed 42. Results are reported as AUROC and AUPRC. eQTL metrics are calculated within each tissue and then averaged without weighting by tissue size.

Positive examples comprise 3.7% of the ETGP test set and 4.4% of the combined eQTL test sets. We therefore emphasize AUPRC alongside AUROC. The combined eQTL prevalence describes the pooled test composition; individual tissue prevalences determine the corresponding random-ranking reference levels.

Published DNALongBench results are included as reference values rather than rerun under our adaptation protocol.

#### GFMBench-API: context expansion

GFMBench-API [12] expands variant-centered windows using genuine surrounding genomic sequence. Additional flanking sequence is not assumed to improve prediction. The evaluation measures how predictive performance changes as context grows.

##### Zero-shot BRCA1 prediction

Contexts range from 1K to 131K bp. DNABERT-2 uses the masked-token log-likelihood ratio at the variant site. Evo2 uses the *L*_2_ distance between reference and alternative sequence embeddings. Both are evaluated using AUROC. Because these scoring functions differ, context-expansion trends are compared within each model family.

##### Supervised causal eQTL and mQTL classification

Contexts range from 1K to 32K bp. Linear prediction heads are trained over frozen backbone representations. The default configuration uses AdamW for three epochs, a learning rate of 3 × 10^−5^, weight decay of 0.01, and batch size 32. DNABERT-2 results are reported using AUROC, while Evo2 results use accuracy, matching the presented experiments.

##### SparsePT inference configuration

In the DNABERT-2 context-expansion experiments, the SparsePT checkpoint is evaluated with YaRN scaling. These results therefore reflect sparse pretraining combined with inference-time scaling.

#### Short-context retention

Short-context experiments compare the DNABERT-2 ALiBi, DRoPE, and SparsePT configurations.

GUE evaluations use frozen-backbone supervised probes for transcription-factor binding, promoter prediction, and three-class splice-site prediction at 100, 300, and 400 bp, respectively. Performance is reported using MCC, AUROC, and AUPRC.

BEND evaluates expression-effect and disease-variant prediction zero-shot using 1,024-bp inputs. AUROC and AUPRC are reported. Relative changes are calculated against the corresponding ALiBi result:

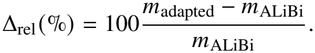

Relative changes in splice-site MCC are omitted because the baseline is close to zero.

## Notes

### Competing Interest Statement

The authors have declared no competing interest.

